# Optimized population-level pathway enrichment framework and comparison with patient-level approaches: application to glioblastoma

**DOI:** 10.64898/2026.11.25.769212

**Authors:** Thibault Delobel, Jorge Bretones Santamarina, Kévin Spinicci, Clémentine Decamps, Sophie Postel-Vinay, Maïte Verreault, Ahmed Idbaih, Magali Richard, Annabelle Ballesta

## Abstract

Dysregulation of intracellular regulatory networks in disease is traditionally investigated through differential expression (DE) analysis of pathological and control samples, followed by pathway enrichment analysis. Despite the availability of reliable enrichment methods, their ability to identify truly dysregulated pathways from omics datasets can still be improved. Here, we developed an optimized pathway enrichment framework to address pathway redundancy and limitations of leading enrichment algorithms, and compared this population-level approach with an individual-based enrichment strategy in glioblastoma. To define gene sets, we selected Reactome, a comprehensive, widely used, and actively maintained pathway database. Its tree-based structure generates substantial pathway overlap, potentially violating the independence assumption underlying many enrichment algorithms. To address this issue, we developed a pruning algorithm that leverages this hierarchical structure, to produce a reduced database containing 84% fewer pathways while retaining 97% of the genes, thereby facilitating biological interpretation. Benchmarking on semi-synthetic datasets showed that the pruned database improved the area under the precision recall curve (AUPR) and recall among the top 30 pathways while yielding comparable AUPR across the top 100 pathways. We then benchmarked GSEA and ROntoTools, two top-performing enrichment methods, both separately and in combination. The combined strategy improved AUPR, recall and ranking of true-positive pathways while maintaining comparable precision.

We applied this optimized pipeline to transcriptomic data from the CPTAC-3 glioblastoma (GBM) cohort and confirmed the upregulation of established GBM-associated processes, including cell proliferation, DNA repair and gene transcription, and highlighted less-studied processes such as senescence and post-translational protein modifications. GBM subtype-specific analyses revealed strong enrichment of immune-related pathway in mesenchymal tumors and increased cell cycle activity in proneural tumors. To complement this population-level findings, we conducted individual-level analyses using PenDA for DE analysis, followed by overrepresentation analysis for pathway enrichment. These analyses revealed substantial interpatient heterogeneity: extracellular matrix organization was the most recurrently perturbed pathway, affecting over 90% of patients whereas nearly 70% of pathways were perturbed in fewer than 10% of patients. When comparing the top 30 pathways obtained using both approaches at the cohort level, 16 out of 44 pathways were shared between both enrichment strategies. Pathways identified as strongly dysregulated at the population level also tended to exhibit perturbations across a larger proportion of individual tumors.

Overall, this work provides an optimized pathway enrichment pipeline for population-level analysis and highlights the complementary value of population- and individual-level approaches for characterizing shared pathway alterations and patient-specific molecular heterogeneity in GBM.

## INTRODUCTION

Cancer is characterized by dysregulated intracellular regulatory networks, the investigation of which can reveal targetable vulnerabilities for improved therapeutic strategies. Omics profiling of patient tumor samples, particularly transcriptomic analysis enables comparisons of gene expression across conditions. Differential expression (DE) analysis is commonly used to identify genes that are upregulated or downregulated following perturbations, using tools such as edgeR ^1^, Limma ^2^, and DESeq2^3^ when biological replicates are available. When only one sample is available per condition, as is often the case in individual-level analyses of patient cohorts, the statistical assumptions underlying these methods are not met, limiting the available options to a few algorithms, including PenDA ^4^ and Rankcomp ^5,6^, the latter of which has been shown to perform less effectively than PenDA ^4^.

DE analysis often yields long lists of dysregulated genes that are difficult to interpret biologically. Pathway enrichment and gene set analyses address this challenge by grouping genes into sets based on shared cellular functions or disease associations, thereby reducing dimensionality and generating shorter lists of altered pathways that facilitate biological interpretation ^7^. Three generations of pathway enrichment algorithms have been developed ^7^. First-generation methods, known as over-representation analysis (ORA), test whether pathways are enriched in a selected gene list relative to a background gene set ^8^. These methods generally use a cropped list of the most DE genes and do not account for effect sizes. Second-generation functional class strategies analyze all measured genes ranked by a quantitative metric, typically the *log*_2_ fold change (*log*_2_*FC*) in gene expression between conditions. These methods capture both large changes in individual genes and smaller, coordinated modifications across gene sets ^8^. Third-generation algorithms additionally incorporate pathway topology, which describes the interactions among genes within a pathway ^8^.

Across all three generations, Gene Set Enrichment Analysis (GSEA), a second–generation algorithm, is the most widely cited method in PubMed ^9^, although first-generation ORA methods are also frequently used, especially when a quantitative metric for gene ranking is not available ^10,11^. One of the most comprehensive benchmarks published to date evaluated 13 enrichment methods across several human and mouse datasets ^12^. It found that the topology-based ROntoTools method performed best, closely followed by GSEA, whereas ORA ranked last. More recently, GSEA was also shown to outperform other methods that do not incorporate network information ^13^. The comparatively poor performance of ORA reflects its binary treatment of DE results, which discards fold-change information, and its assumption of gene independence, despite largely documented interactions among genes. Thus, ORA may only be favored when no quantitative ranking metric is available to rank gene differential expression. Even the best performing enrichment methods show only moderate success in identifying truly dysregulated pathways, highlighting the need for further methodological development ^12^. Several studies have demonstrated that the combination of complementary enrichment methods can improve the identification of relevant pathway perturbations compared to the use of individual tools alone ^14,15^. These findings motivated us to develop an enrichment analysis pipeline that combines GSEA and ROntoTools, the two best-performing methods identified in the above-mentioned benchmark ^12^.

Beyond the choice of algorithm, enrichment analysis also strongly depends on the gene set library used to define biological pathways ^16^. In this study, we focused on Reactome, a frequently updated resource covering a broad range of cellular processes and diseases ^17^. Reactome has a hierarchical, tree-based structure, in which broad pathways are split into smaller child gene sets at each level of the tree, until reaching its leaves. This organization increases the number of gene sets tested and creates substantial gene overlap among pathways, potentially violating the assumption of pathway independence made by most enrichment algorithms. Several strategies have been developed to address this issue. Some enrichment methods explicitly account for pathway overlap within their underlying algorithms ^18,19^, while another strategy relies on visualization approaches, such as enrichment maps, to facilitate the interpretation of overlapping pathways ^20^. Here, we propose a novel pruning algorithm that exploits the hierarchical structure of Reactome to reduce pathway redundancy, potentially improving gene set analysis performance.

After the design and benchmark of an optimized enrichment framework, we applied it for the study of glioblastoma (GBM), the most frequent and aggressive brain tumor in adults ^21,22^. GBM current standard of care consists of maximal safe tumor resection followed by radiotherapy combined with cycles of temozolomide-based chemotherapy ^23^. Despite intensive research, patient outcomes have improved only modestly in recent years and median survival among treated patients remains approximately 15 months ^24^. In addition, nearly all tumors recur, with reduced sensitivity to therapy, underscoring the need to identify novel targetable vulnerabilities ^25^. GBM frequently involves genetic alterations of p53, receptor tyrosine kinases and cell cycle networks ^26^. GBM also exhibits substantial inter-patient heterogeneity at the molecular, cellular, metabolic and tumor microenvironment (TME) levels ^27–33^. At the transcriptomic level, Verhaak et al. initially identified four molecular subtypes: Proneural (PN), Neural (NL), Classical (CL) and Mesenchymal (MES) ^30^. Subsequent work by Wang et al. suggested that the Neural subtype largely reflects the presence of non-malignant neural cells rather than a distinct transcriptional state, supporting the use of a three-subtype classification comprising PN, CL and MES tumors ^31^, which we used to investigate inter-patient molecular heterogeneity in GBM.

We investigated gene- and pathway-level alterations in GBM using the Clinical Proteomic Tumor Analysis Consortium glioblastoma cohort (CPTAC-GBM) ^34^. This cohort has been extensively characterized in two major multi-omics studies by Wang et al. ^35^ and Liu et al. ^36^. Whereas the initial study by Wang et al. included no normal brain or control samples, Liu et al. incorporated eight adjacent non-tumor brain tissue samples. However, the latter study did not examine GBM-associated transcriptional alterations relative to these controls. We addressed this gap by comparing transcriptional profiles between GBM and adjacent non-tumor brain tissue samples.

In this study, we first benchmarked on semi-synthetic data a novel enrichment pipeline based on the use of i) a pruned version of the Reactome pathway database and ii) a combination of GSEA and ROntoTools algorithms for gene set analysis. We then applied this pipeline to the CPTAC-GBM transcriptomics datasets to investigate gene expression alterations between tumor and adjacent tissues. At the population level, we compared all tumor samples in the cohort, or those belonging to specific GBM subtypes, with all control samples. To account for the substantial inter-patient heterogeneity of GBM, we also conducted an individual-level analysis comparing independently each tumor sample with the control samples using existing methods. Finally, we assessed the consistency between individual- and population-level findings to distinguish alterations shared across patients from patient-specific molecular perturbations.

## MATERIALS AND METHODS

### Pruned, cropped and full Reactome pathway databases

Pathways were defined using version 90 of the Reactome database (RRID:SCR_003485) ^17^. Reactome has a tree-like structure in which the largest pathways -also referred to as categories– are subdivided into smaller pathways. Because redundancy within this hierarchy may impair enrichment analysis, we developed a two-step algorithm to prune the database. The first step follows a top-down approach, removing pathways that are too large (more than *max_size_* genes), too small (fewer than *min_size_* genes), or redundant (those that can be subdivided into smaller child pathways within the specified size limits without gene loss). Note that excluding pathways that are too small or too large may also remove genes that are not represented in any other pathway. The second step is bottom-up and further excludes pathways nested within larger pathways that meet the size criteria defined in the first step. The parameters *min_size_* and *max_size_* were varied over the ranges [0, 50] and [10, 2500] genes, respectively. For benchmarking, we also used a *cropped* version of Reactome comprised of pathways containing between *min_size_* and *max_size_* genes, without excluding nested pathways. For gene set analysis, pathway definitions were specified as a Gene Matrix Transposed (GMT) file corresponding to a full, cropped, or pruned version of Reactome.

### Population-level differential gene expression analysis and pathway enrichment

Differential gene expression analysis was performed using limma ^2^ and genes were ranked by their t-statistics. ROntoTools ^37^ and pre-ranked Gene Set Enrichment Analysis (GSEA), were selected for pathway enrichment analysis because they were the best performing methods in one of the most comprehensive benchmark available ^12^. GSEA is a second-generation method based on functional class scoring that evaluates whether the genes belonging to a predefined gene set are non-randomly distributed within a ranked gene list. Its pre-ranked version applies a Kolmogorov–Smirnov-like running-sum statistic to a ranked list of differentially expressed genes. ROntoTools is a third-generation topology-based method that computes a pathway perturbation score from the pathway graph, in which nodes, corresponding to genes, are weighted according to the significance of their differential expression. For each method, Benjamini–Hochberg correction was applied to account for multiple testing, yielding adjusted p-values for each pathway (*p − adj*) which were then used to rank pathways.

Given the relatively low discovery rates reported for these two enrichment methods ^12^, we explored whether combining them using an OR rule could improve performance. This strategy was also motivated by their complementary characteristics: ROntoTools requires documented pathway topology and does not indicate the direction of pathway dysregulation, whereas GSEA can be applied to any gene set and provides directional information through the Normalized Enrichment Scores (NES). Results from both methods were merged by assigning to each pathway a combined rank calculated as the geometric mean of its ranks from the two methods and the lower of the two *p_a_dj* values. The significance threshold for *p − adj* was set to 0.05.

GSEA was performed using the GSEApy Python package (version 1.1.4) ^38^. ROntoTools analyses were conducted using the ROntoTools R package (version 2.30.0) ^37^. The complete enrichment workflow was implemented in a dedicated Python package that takes as input a GMT file and a list of perturbed genes with an associated ranking statistic.

### Generation of semi-synthetic datasets with known pathway enrichment status

To benchmark different enrichment strategies, we generated semi-synthetic omics datasets with known pathway enrichment status using the FANGS package ^39^. Semi-synthetic data provide a controlled alternative to real-world datasets, for which the true enrichment status of pathways is generally not available, as experimental validation is typically performed only for selected pathways predicted as enriched ^12,13,40,41^. This approach enables the generation of datasets with a predefined ground truth, allowing the direct assessment of each method’s ability to identify truly perturbed or unperturbed pathways. Furthermore, it allows the systematic investigation of different factors influencing method performance. However, perturbations are randomly injected into the semi-synthetic data, independently of the underlying pathway topology. This may put topology-based approaches, such as ROntoTools, at a disadvantage, as the simulated perturbations do not necessarily reflect the coordinated changes in gene expression or protein abundance of real perturbations.

Semi-synthetic data was generated from comprehensive transcriptomic and proteomic datasets available in a panel of isogenic HAP1 cell lines carrying mutations in chromatin modifiers, namely ARID1A, ARID1B, ARID2, PBRM1, SMARCA2, SMARCA4, EED, BAP1, KMT2C, KMT2D, and CREBBP, with three to six replicates available per cell line ^42^. These datasets were selected because they encompass diverse mutations and may therefore capture a broad spectrum of cancer-related alterations, documented at both the transcript and protein levels in the same experimental models. For pathway enrichment analysis, all mutant cell lines were pooled into a single knock-out (KO) condition and compared with the wild-type (WT) cell line. Following the FANGS framework, the original transcriptomic and proteomic datasets were first centered to remove the biological signal while retaining the experimental and biological noise. An artificial signal was then introduced by imposing overexpression for a subset of genes of a selected pathway between WT and KO conditions, to induce its enrichment. This pathway dysregulation was characterized by two parameters: *π*, the proportion of modified genes within the pathway, and *τ* , a parameter controlling the magnitude of expression shift, expressed as a multiple of the gene-specific standard deviation (*σ_g_* ). In FANGS, expression shifts are introduced additively on normalized, log2-transformed expression values (*E*), according to:

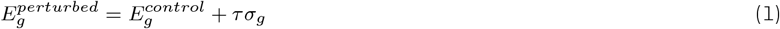

where *σ_g_* denotes the standard deviation of the normalized expression values of gene *g*. To generate realistic pairs of *τ* and *π*, we first estimated their joint distribution from all biological data used in this study, namely the HAP1 transcriptomic and proteomic datasets ^42^, and the CPTAC3-GBM transcriptomic dataset ^34^. For each dataset and each pathway in the pruned Reactome database, we estimated *π* as the proportion of significantly differentially expressed genes within the pathway:

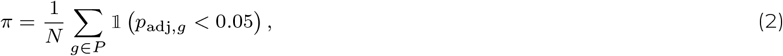

where *P* denotes the set of genes of a given pathway, *N* its size, and *p*_adj*,g*_ the adjusted p-value for gene *g* obtained from limma analysis comparing tumor and control samples. To estimate *τ* from biological data, we calculated the absolute standardized log_2_ *FC* for each significantly differentially expressed gene. Since limma was applied to normalized, log2-transformed expression data, its estimated log_2_ *FC* corresponds to the difference in mean expression between tumor and control samples on the same scale as the additive expression shifts introduced by FANGS. Consequently, these fold-changes provide an estimate of the expression shifts that can be directly standardized using the gene-specific standard deviations to obtain *τ* values comparable to those used in FANGS. The pathway-level *τ* was then obtained as the mean of these gene-specific estimates:

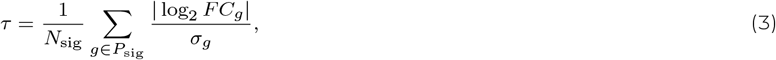

where *P*_sig_ is the subset of significantly differentially expressed genes within the pathway, *N*_sig_ its size, log_2_ *FC_g_* the log_2_ *FC* of gene *g*, and *σ_g_* the standard deviation of its expression across samples. We subsequently fitted a bivariate Gaussian kernel density estimator (KDE) to the resulting estimated pairs of *τ* and *π*, using the *gaussian_kde* function from the Python package SciPy (version 1.18.1). Finally, we sampled 25 pairs of *τ* and *π* according to the estimated joint probability density, thereby selecting parameter combinations according to their frequency in the real datasets (Supplementary Fig. 1). Using either transcriptomic or proteomic data, semi-synthetic datasets were generated for two pathways: a smaller pathway (*ROS and RNS production in phagocytes*, within the *Immune System* category, R-HSA-1222556, 36 genes), and a larger pathway (*Ub-specific processing proteases*, within *Protein Metabolism*, R-HSA-5689880, 205 genes). For each condition, 100 bootstrap datasets were generated by permuting the WT and KO labels assigned to the replicates.

### Benchmark of enrichment strategies

The performance of each pathway enrichment strategy was evaluated using semi-synthetic datasets generated with the FANGS package ^39^. In this framework, the artificially enriched pathway was the only true positive instance, whereas pathways sharing no gene with it were defined as negative instances. Pathways overlapping with the artificially enriched pathway were excluded from the benchmark because their true enrichment status could not be established. The injected pathway was classified as a true positive (TP) when correctly identified by the algorithm and as a false negative (FN) otherwise. Non-overlapping pathways were classified as true negatives (TN) when not detected and as false positives (FP) otherwise. Given this rare signal recovery setting in which positive instances were substantially outnumbered by negative instances, performance was assessed using precision, recall and Area Under the Precision–Recall curve (AUPR). These metrics were computed both across the full pathway database and for subsets of top-ranked pathways according to p-adj values, with various cutoffs (@*k*), reflecting researchers’ typical focus on highest-ranked results. For each metric, the final value was calculated as the mean across the 100 bootstrap replicates. The position of the artificially enriched pathway was additionally assessed using its reciprocal rank (RR), defined as the inverse of its rank.

Differences between enrichment strategies were assessed by fitting a factorial linear model with interaction terms to the evaluation metrics and performing analysis of variance (ANOVA). Explanatory variables included pathway size (small or large), data type (transcriptomic or proteomic), the effect size of the gene expression perturbation (*τ* ), the proportion of modified genes within the pathway (*π*) and either the Reactome version (pruned, cropped, full) or the enrichment strategy (GSEA, ROntoTools, combined pipeline). This approach enabled comparisons among the different Reactome versions or enrichment strategies across all tested conditions while accounting for potential interaction and confounding effects. Normality of residuals was assessed visually using residual distribution plots and quantile–quantile (Q–Q) plots. Pairwise comparisons were performed using Tukeys Honestly Significant Difference (HSD) post-hoc tests.

### Glioblastoma transcriptomic data acquisition and preprocessing

Patient data and bulk transcriptomic profiling from the Clinical Proteomic Tumor Analysis Consortium glioblastoma multiforme cohort (CPTAC-GBM), generated by the National Cancer Institute was used for investigation ^34^.The choice of transcriptomics over proteomics datasets was motivated by the availability of control non-tumor adjacent samples in the gene expression data. The RNAseq data were retrieved from the Genomic Data Commons (GDC) portal of The Cancer Genome Atlas (TCGA) (Data Release 45.0, December 04, 2025) ^43,44^. The dataset comprises 188 tumor samples and 7 adjacent normal tissue samples, all sequenced using the Illumina HiSeq 4000 platform. Importantly, tumor and non-tumor samples were processed using the same sequencing platform and protocols, reducing potential technical variability and minimizing batch effects, thereby facilitating a more reliable comparison between both groups.

Raw count data were filtered based on Ensembl gene biotype annotations ^45^ to retain only protein-coding genes. Lowly expressed genes were filtered using the filterByExpr function from the edgeR package (version 4.0.16) ^1^. Filtered raw counts were then normalized using the trimmed mean of M-values (TMM) method implemented in the edgeR package, followed by a mean–variance modeling transformation using the *voom* function from the limma package (version 3.58.1) ^2^. The resulting log_2_-transformed expression values were used for downstream differential expression analyses.

To enable stratified analyses, each GBM transcriptomic sample was matched to its molecular subtype according to the Verhaak classification ^30^ using GBMcRegMap in CoRegQuery mode ^46^. Neural-like tumors were excluded from the analysis, as the neural-like expression profile has been suggested to reflect low tumor purity rather than a distinct tumor cell state ^31^. Tumor purity and cell-type composition were estimated for each sample using GBMdeconvoluteR ^47^, based on the list of marker genes from Ruiz-Moreno et al. ^48^ defining the four neoplastic cell states described by Neftel et al. ^27^, complemented by 16 additional markers representing immune and brain-resident cell populations.

Principal component analysis (PCA, Python scikit-learn package, version 1.9.1) and pairwise Pearson correlation analysis (Python *corr* function pandas, version 3.0.6) were performed to assess the overall dataset structure and identify potential outliers.

### Population-level differential gene analysis and pathway enrichment of CPTAC-GBM transcriptomic profiling

The population-level approach aimed to identify biological pathways consistently deregulated relative to control brain samples, either across all GBM tumor samples or within tumor subgroups defined by molecular subtypes (Proneural, Classical and Mesenchymal) ^30^. Differential expression analysis was performed using the limma framework ^2^. Genes were ranked by their moderated t-statistics and the resulting ranked list was analyzed using the optimized enrichment pipeline validated in the benchmark. This pipeline combines GSEA and ROntoTools, and uses the pruned Reactome database restricted to pathways containing 10500 genes.

To visualize the results, an enrichment map was generated in Cytoscape (version 3.10.1) using the EnrichmentMap plugin (version 3.5.0) ^20^. This approach enables a network-based representation of pathway enrichment, providing a global overview of perturbed biological processes. The layout was manually refined to group pathways according to Reactome categories.

### Individual-level differential gene analysis and pathway enrichment of CPTAC-GBM transcriptomic profiling

This approach identified patient-specific pathway dysregulation relative to control samples, thus enabling the assessment of interpatient variability. Because only one observation was available per patient, conventional population-level differential expression methods such as limma were not applicable. Differential expression analysis was therefore performed using PenDA (version 0.1.0) ^4^, a rank-based method that uses control samples to establish a baseline ordering of reference genes based on their expression levels. PenDA identifies dysregulated genes in individual tumor samples by detecting significant deviations from this reference ranking. Genes with consistently higher or lower relative ranks compared to the control distribution are classified as up- or down-regulated, respectively. PenDA hyperparameters were set according to the recommendations provided in the original documentation: *threshold* = 0.9, *quant_test* = 0.3, and *factor_test* = 1.2.

Unlike the limma-based population-level analysis, PenDA yields an unranked list of differentially expressed genes, precluding the use of rank-based enrichment methods such as GSEA or ROntoTools in this workflow. We therefore performed over-representation analysis (ORA) which does not require a quantitative ranking metric, using the pruned Reactome database restricted to pathways containing 10500 genes. ORA was performed using the *enrichr* function from the GSEApy Python package ^38^. All genes included in the CPTAC-GBM transcriptomic dataset after filtration were used as background genes. Up- and down-regulated gene lists were analyzed separately to improve interpretability and statistical robustness relative to analyses of a single combined gene list, as previously reported by Hong et al. ^49^. Pathway p-values were corrected for multiple testing using the Benjamini–Hochberg procedure, with a significance threshold of 0.05 for the adjusted p-values (*p − adj*).

## RESULTS

### An algorithm for pruning the Reactome database

Reactome pathways are organized in a tree-based structure where the largest pathways - also called categories - are broken down into smaller ones, creating a large redundant structure that may impair enrichment performance by increasing the burden of multiple testing correction ^11^ and violating the assumption of pathway independence ^50^. We therefore developed an algorithm to prune the Reactome database by removing too small, too large or nested pathways, and assess the performance of the resulting databases in enrichment analyses (see Methods, Fig. 1A,B). Several pruned databases were generated with different minimum and maximum pathway sizes. These thresholds directly influenced the proportion of genes lost (Fig. 1C) which exceeded 30% when the maximum pathway size was below 250 genes. Above this threshold, gene loss was confined to two categories: *Sensory Perception* and *Gene Expression* (Fig. 1D). When the maximum pathway size exceeded 250 genes, increasing the minimum pathway size above 15 genes substantially reduced the number of retained pathways, leaving 5 to 20% of the original database (Fig. 1E).

**Figure 1:**
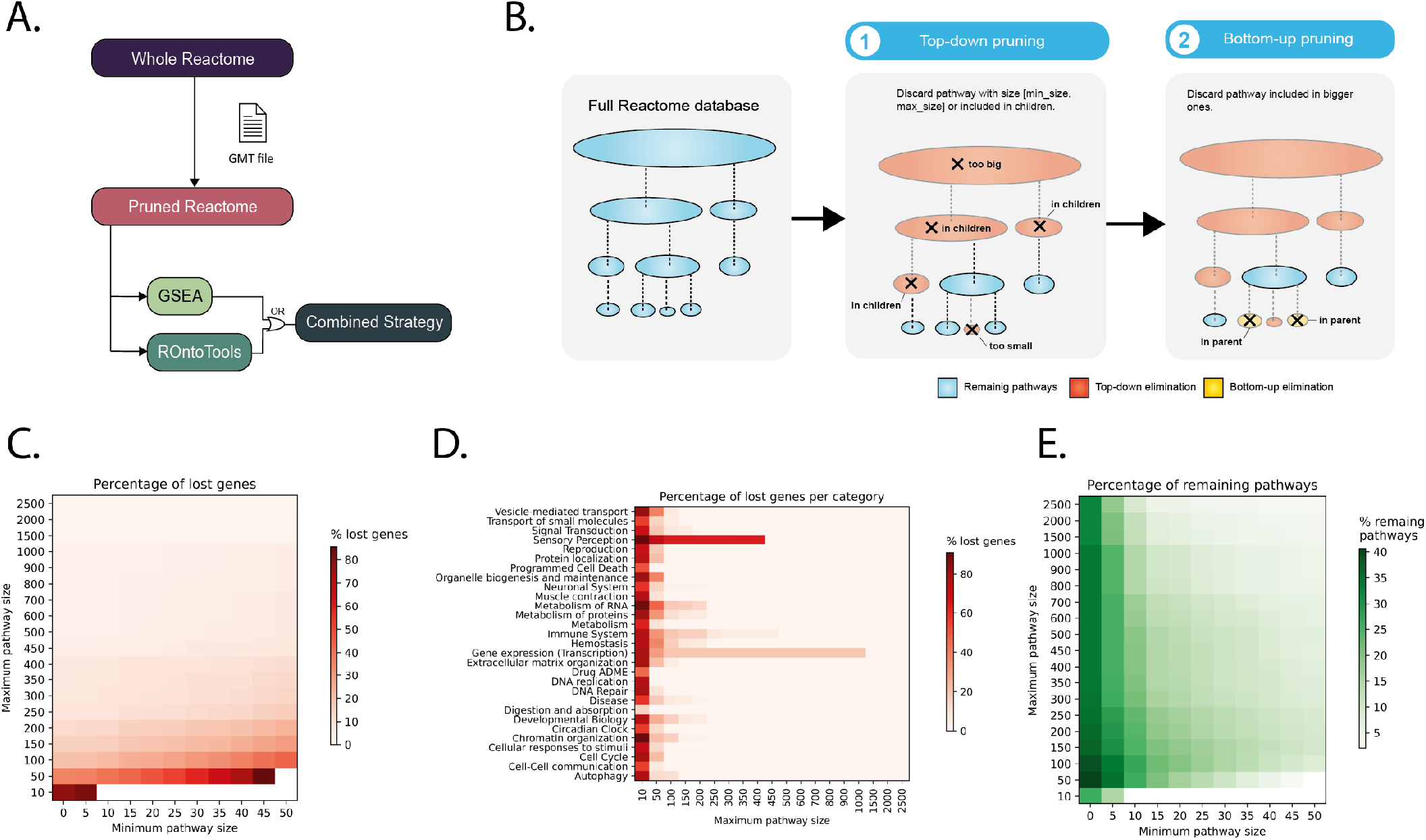
Pruning Reactome pathway database. (A) Schematic overview of the optimized enrichment pipeline using Reactome pruning for pathway definition followed by an enrichment strategy combining GSEA and ROntoTools. (B) Details of the Reactome database pruning pipeline. (C) Heatmap showing the percentage of genes lost in the Reactome database for different combinations of minimum and maximum pathway size thresholds used in the pruning algorithm. (D) Heatmap showing the percentage of genes lost across Reactome categories for different maximum pathway size thresholds applied during the pruning process. (E) Heatmap showing the percentage of retained pathways in the Reactome database for different combinations of minimum and maximum pathway size thresholds used in the pruning algorithm.

Based on these results, we focused subsequent analyses on the pruned Reactome database retaining pathways containing 10 to 500 genes, thresholds commonly used in the literature. This database retained the vast majority of Reactome genes (10,999 of 11,360 genes; 97%) while reducing the number of pathways from 2630 to 417 (15.86% retained). The 361 discarded genes (3%), including 332 in the *Gene Expression* category, corresponded to species included in an exceedingly large pathway, which were not represented in any of its child pathways, resulting in their loss during the top-down pruning step.

### Benchmarking of pruned, cropped and full Reactome versions

We next benchmarked the selected *pruned* Reactome database, which retains pathways containing 10–500 genes, against both the *full* database and a version filtered using the same size thresholds but without removing nested pathways, hereafter referred to as the *cropped* Reactome. Including the cropped database made it possible to distinguish the effects of pathway size filtering from those of redundancy reduction. This comparison is also relevant to practical applications, as the full Reactome database is rarely used without size filtering since several methods, including GSEA, impose minimum and maximum gene set size thresholds that exclude pathways outside a predefined range.

The benchmark used semi-synthetic datasets generated from experimental transcriptomic and proteomic profiles of WT and KO conditions, spanning multiple DE and pathway dysregulation effect sizes (see Methods). In each scenario, a single pathway was artificially enriched and treated as the only true positive pathway, while all non-overlapping pathways were considered true negatives. The performance of the combined GSEA–ROntoTools enrichment pipeline was evaluated on these pathways using precision, recall, and the area under the precision–recall curve (AUPR), evaluated for the k first ranked pathways, k ranging from 1 to 100, together with the reciprocal rank of the artificially enriched pathway.

A significant overall effect of the Reactome version was identified for the reciprocal rank of the true positive pathway computed by the enrichment pipeline (ANOVA single factor effect, p = 0.027), with slightly better average performance with the pruned database as compared to the cropped or full ones although post hoc pairwise comparisons did not identify any statistically significant differences between the three versions (Tukey’s HSD post-hoc; p > 0.05, Fig. 2B).

**Figure 2:**
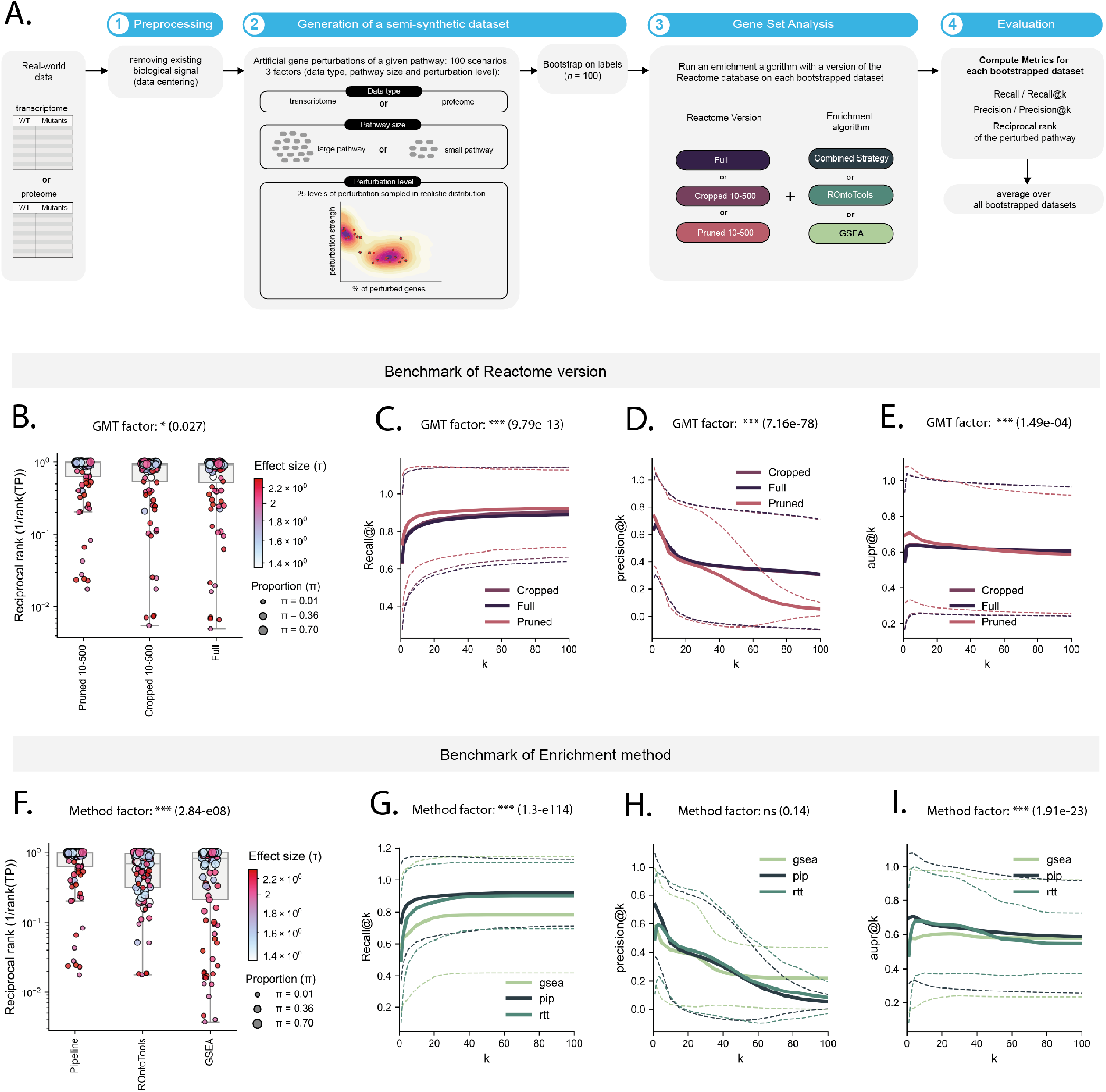
Benchmark of the optimized enrichment pipeline. (A) Schematic overview of the benchmarking framework used to evaluate the different versions of Reactome and enrichment algorithms. (B-E) Performance of the combined enrichment pipeline using the pruned, cropped or full Reactome versions. (B) Boxplots showing the reciprocal rank of the true-positive (TP) pathway across all benchmark scenarios. Individual scenarios are overlaid, with dot colors indicating the pathway perturbation effect size (*τ* ) and dot sizes representing the proportion of perturbed genes within the pathway (*π*). (C-E) Recall@k, precision@k and AUPR@k computed for each k value, ranging from 1 to 100. Solid and dashed lines indicate the average and standard deviation across benchmark scenarios, respectively. (F-I) Performance of GSEA, ROntoTools and the combined GSEA–ROntoTools pipeline. (F) Boxplots showing the reciprocal rank of the TP pathway across all benchmark scenarios. Individual scenarios are overlaid, with dot colors indicating the pathway perturbation effect size (*τ* ) and dot sizes representing the proportion of perturbed genes within the pathway (*π*). (G-I) Recall@k, precision@k and AUPR@k computed for each k value, ranging from 1 to 100. Solid and dashed lines indicate the average and standard deviation across benchmark scenarios, respectively.

The pruned Reactome version yielded significantly higher recall@k but lower precision@k than with the cropped and full versions for k values between 1 and 100 (ANOVA followed by Tukey’s HSD post-hoc test; pruned vs full: p < 0.0001; pruned vs cropped: p < 0.0001, Fig. 2C,D). However, AUPR@k did not differ significantly among the three Reactome versions for the top 100 pathways (ANOVA post-hoc, p > 0.05, Fig. 2E ).

When the evaluation was restricted to the top 30 pathways (k = 1-30), the improvement in recall@k with the pruned database was more pronounced (ANOVA post-hoc; cropped vs pruned: p = 0.0009; full vs pruned: p = 0.0002) and whereas differences in precision@k were no longer statistically significant (p = 0.787). These findings suggested that pruning improved the discovery rate among the highest-ranked pathways without compromising precision. The pruned version also achieved higher AUPR@k values within the top 30 pathways (ANOVA post-hoc: cropped vs pruned: p < 0.0068; full vs pruned: p < 0.0039).

Overall, across the top 100 pathways, the pruned pathway databases improved recall@k at the expense of precision@k, with no significant difference in AUPR@k. By contrast, when focusing on the top 30 pathways - a range commonly considered in biological investigation-, the pruned Reactome database proved superior as it increased AUPR@k and recall@k, while not compromising precision@k. Together with the improved biological interpretability afforded by reduced gene set databases, these results motivated the selection of the pruned Reactome version for all subsequent analyses.

### Benchmark of enrichment strategies

We next investigated whether combining GSEA and ROntoTools could improve enrichment performance compared with each algorithm applied independently. Based on the results of the previous section, we used the pruned Reactome database for pathway definition. The three enrichment strategies (GSEA, ROntoTools and their combination), were evaluated using the same semi-synthetic datasets as those used to compare the different versions of Reactome (see Methods). Enrichment performance was evaluated using precision, recall, and the area under the precision–recall curve (AUPR) at k, for k ranging from 1 to 100, together with the reciprocal rank of the artificially enriched pathway.

The combined pipeline predicted a significantly better reciprocal rank of the true positive pathway than GSEA or ROntoTools used alone, (ANOVA post-hoc; pipeline vs GSEA: p = 0.011; pipeline vs ROntoTools: p = 0.0047, Fig. 2F).

Similarly, the combined pipeline significantly improved Recall@k compared with both individual algorithms (ANOVA post-hoc: pipeline vs GSEA: p < 0.0001; pipeline vs ROntoTools: p < 0.0001, Fig. 2G).

Precision@k did not differ significantly among the three methods (ANOVA single factor effect p > 0.05, Fig. 2H), as a consequence of a concomitant increase in true positive (TP) and false positive (FP) instances for the combined pipeline (Supplementary Fig. 2). Because each simulation contained only one positive, the recall was equal to the number of TP and was improved by the combined pipeline as stated above. Since precision is defined as *TP/*(*TP* +*FP* ), the concomitant increase in FP counts explained why precision@k were not different among methods. This is consistent with the OR rule used to combine algorithms, which increases the number of discoveries but also introduces additional false positives.

Regarding AUPR@k, the combined pipeline achieved significantly higher values than GSEA and ROntoTools (ANOVA post-hoc: pipeline vs GSEA: p < 0.0001 and pipeline vs ROntoTools: p = 0.0012, Fig. 2I). This suggests that combining both methods could improve enrichment performance across a broad range of significance thresholds.

Overall, for the tested semi-synthetic datasets, combining GSEA and ROntoTools improved enrichment performance compared with either method used independently. The combined pipeline achieved higher reciprocal ranks and recall@k, indicating an improved ability to identify and rank the artificially enriched pathways. Precision@k remained comparable between methods. The significantly higher AUPR@k of the combined pipeline confirmed the overall performance improvement across a broad range of significance threshold. Taken together, these results support the use of the combined GSEA–ROntoTools pipeline for subsequent analyses.

### GBM transcriptomic dataset overview

We next sought to characterize pathway dysregulation in GBM using the optimized enrichment pipeline described above. To this end, we analyzed patient information and bulk transcriptomic data from the Clinical Proteomic Tumor Analysis Consortium glioblastoma multiforme cohort (CPTAC–GBM), comprising 188 tumor samples and 7 adjacent non-tumor tissue samples with available RNA-seq data ^34,36^.

As an initial quality-control step, we compared the transcriptomic profiles of tumor and control samples using principal component analysis (PCA) and pairwise sample correlation. Control samples were clearly separated from tumor samples, supporting their use as a reference group (Fig. 3A,E). Moreover, tumor purity, defined as the proportion of cancer cells within a biopsy sample, was significantly lower in controls than in tumor samples (t-test, p = 7.83e-11, Fig. 3D). Consistent with these findings, deconvolution analysis revealed that adjacent non-tumor tissue samples were predominantly enriched in neuronal and glial cell populations(Fig. 3F).

**Figure 3:**
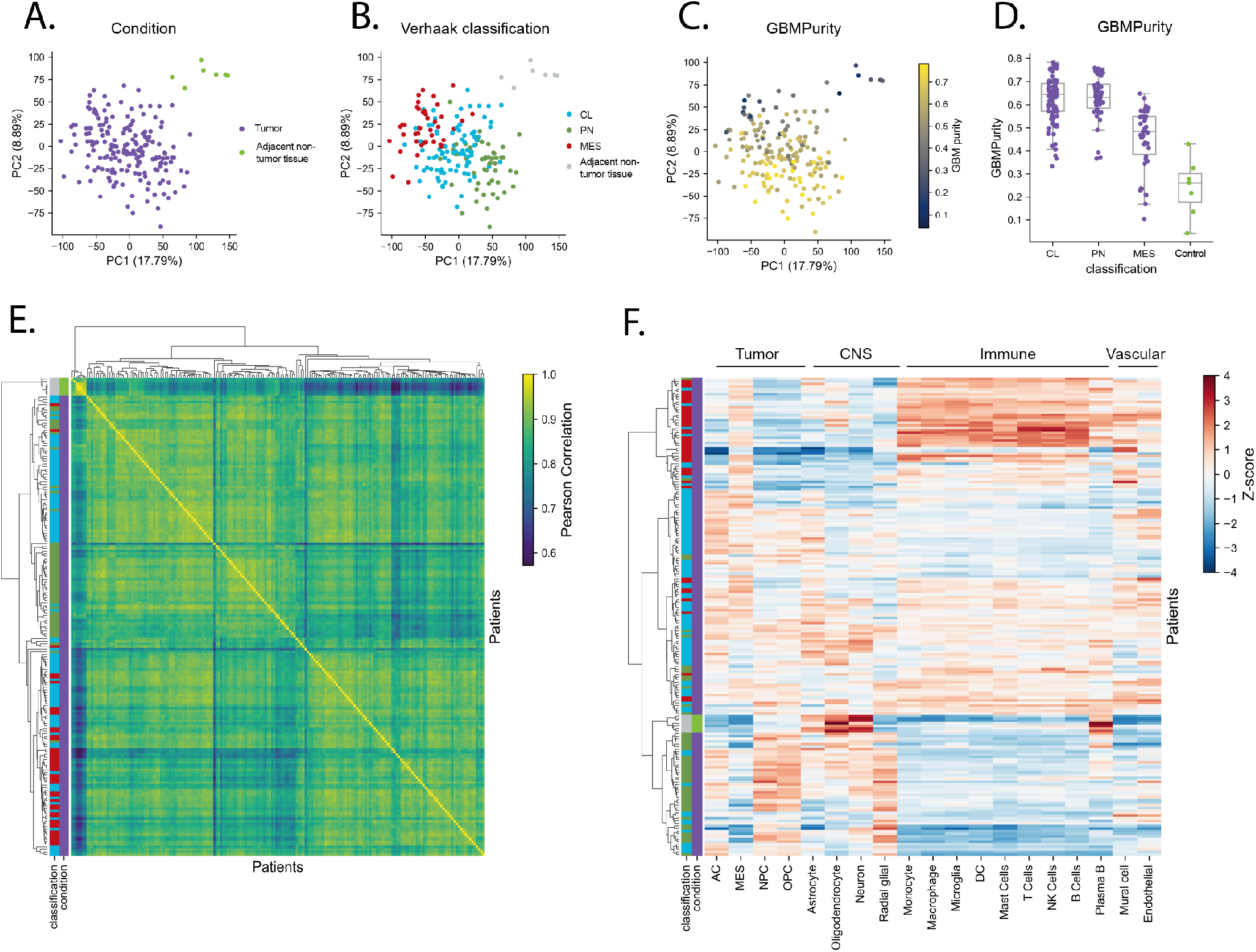
Exploration of GBM-CPTAC RNAseq data. (A) Principal component analysis (PCA) of samples colored by condition (control vs tumor), showing that control samples cluster separately from the main GBM cohort. (B) PCA colored according to Verhaak molecular subtypes, highlighting subtype-specific clustering patterns. (C) PCA colored by tumor purity (GBM purity score), illustrating its contribution to the main sources of variance. (D) Distribution of tumor purity across Verhaak subtypes and control samples, with samples colored by condition. (E) Sample–sample correlation heatmap annotated with metadata. (F) Heatmap of inferred cellular composition across samples, shown as Z-scores.

PCA and pairwise sample correlation also revealed patterns associated with the Verhaak molecular subtypes of GBM. Samples belonging to the same subtype tended to cluster together, indicating that the Verhaak classification effectively captured transcriptomic differences within the dataset Fig. 3B, E). Tumor purity varied along PC2 (Fig. 3C) with lower-purity tumors predominantly belonging to the MES subtype (Fig. 3C,D), that also exhibited marked immune cell enrichment Fig. 3D,F). In contrast, the PN subtype showed higher tumor purity, a greater proportion of malignant cells, predominantly NPC and OPC cells, and very low immune cell infiltration. CL tumors exhibited similarly high purity but heterogeneous cellular composition, with two distinct clusters characterized by low and high immune infiltration, respectively (Fig. 3F).

Overall, these results confirmed the findings of the original publication ^34,35^. Control samples formed a consistent reference group that was sufficiently distinct from tumor samples to support differential analysis. Tumors of different molecular subtypes differed in their transcriptomic profiles, tumor purity, and cellular composition, highlighting biological variability across samples.

### Population-level Enrichment Analysis of GBM transcriptomics profiling

To characterize global transcriptional perturbations in GBM, we applied a population-level differential approach that compared all GBM samples with all adjacent non-tumor tissue samples (Fig. 4A). Guided by our benchmarking results, we used the optimized pipeline based on a pruned Reactome database and the combination of GSEA and ROntoTools algorithms (see Methods). Differential gene expression analysis identified 1625 upregulated and 2236 downregulated genes (Fig. 4B) while enrichment analysis identified 151 upregulated and 48 downregulated pathways (Fig. 4C). To further characterize these perturbations, we combined a network-based visualization of dysregulations across pathway categories with a detailed examination of the most strongly perturbed pathways (Fig. 4C,D).

**Figure 4:**
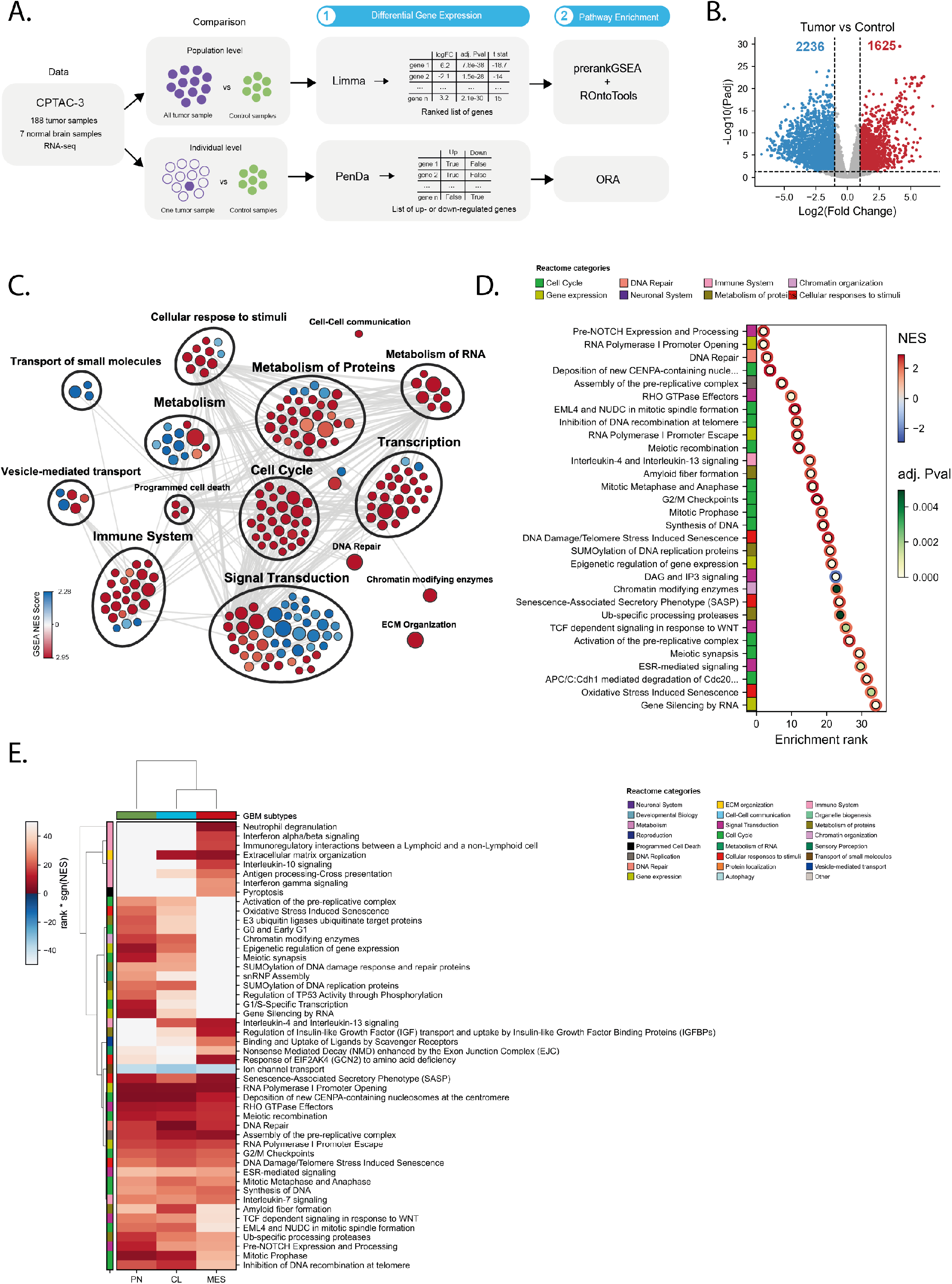
Population-level analysis. (A) Schematic overview of the multi-level pipeline for differential gene expression analysis and pathway enrichment. (B) Volcano plot showing differential gene expression between tumor samples and controls. Red and blue labels indicate the number of significantly upregulated and downregulated genes, respectively. Thresholds of | log_2_ FC| > 1 and *p* − *adj* < 0.05 were applied. (C) Enrichment map of dysregulated pathways identified by the optimized pipeline in tumors versus controls. Nodes represent pathways, and edges indicate gene overlap between pathway pairs. Pathways are grouped by Reactome category. Node color reflects the GSEA NES (red: upregulated; blue: downregulated). Node sizes are proportional to pathway size. (D) Dot plot summarizing pathway enrichment results for the most perturbed pathways. Reactome categories are indicated by color along the y-axis. The outer dot color encodes the GSEA normalized enrichment score (NES), while the inner color represents the pipeline-derived p-value. Pathways are ranked based on the geometric mean of their ranks obtained from ROntoTools and GSEA. (E) Hierarchically clustered heatmap showing the most perturbed pathways across GBM subgroups (top 30 pathways from each subgroup combined). The vertical color bar indicates Reactome pathway categories. The colormap represents the pathway rank in the enrichment analysis, multiplied by the sign of the GSEA NES score.

Cell proliferation emerged as a prominent category of GBM-associated transcriptomic perturbations. Cell cycle pathways were consistently upregulated throughout the entire cell cycle, encompassing the *Activation of the pre-replicative complex* and *DNA synthesis* during S phase, followed by *G2/M Checkpoint* regulation, *mitotic prophase* and *EML4 and NUDC in mitotic spindle formation* during metaphase and anaphase. This was accompanied by perturbations of pathways involved in *CENPA-containing nucleosome deposition at centromeres* and *APC/C:Cdh1-mediated degradation of Cdc20 and other target proteins during late mitosis and early G1*, highlighting the coordinated upregulation of successive cell cycle processes (Fig. 4D). Furthermore, *DNA repair* was the third most enriched pathway.

Similarly, pathways belonging to the *Transcription* category were predominantly upregulated. Two pathways related to RNA polymerase activity ranked among the most strongly perturbed, alongside several others showing more moderate enrichment, collectively suggesting increased transcriptional activity in tumor samples compared with controls. The *Chromatin-modifying enzymes* and *Epigenetic regulation of gene expression* pathways also ranked among the most strongly perturbed, further highlighting alterations in the regulation of chromatin structure and gene expression.

Two senescence-related pathways were also among the most strongly perturbed. *Signal Transduction* was also perturbed. Notably, the *RHO GTPase effector* pathway was among the most strongly perturbed, highlighting this signaling axis as a prominent feature of the GBM perturbation profile (Fig. 4D). Finally, pathways involved in protein metabolism were also predominantly upregulated, with several pathways related to post-translational modifications, such as SUMOylation or Ubiquitination, ranking among the most strongly perturbed.

Stratified analyses performed at the GBM subtype level revealed distinct enrichment profiles across subtypes. The PN subtype exhibited stronger enrichment in cell cycle–related pathways, consistent with a proliferative phenotype, whereas the NL and MES subtypes were strongly associated with upregulation of immune system processes, possibly due to higher immune infiltration (Fig. 3F). *Extracellular matrix organization* emerged as a prominent feature of the CL, MES, and NL subtypes, but was not significantly enriched in PN. Despite these subtype-specific patterns, several pathways were shared across all subtypes, indicating the presence of common molecular alterations. Notably, this included two senescence-associated pathways, pathways related to transcriptional activity, *DNA repair*, and *RHO GTPase effectors*. *Ion channel transport* was the only pathway downregulated across the three subtypes.

Taken together, these findings reveal a common proliferative backbone across GBM accompanied by perturbations in genome maintenance, gene expression regulation, and post-translational protein modifications. In parallel, subtype-level analyses reveal distinct biological signatures, particularly regarding immune-related processes and extracellular matrix organization. However, population-level analyses may mask substantial inter-patient heterogeneity, as patient-specific perturbations can be diluted when samples are analyzed collectively, even with stratified analysis.

### Individual-level Enrichment Analysis of GBM transcriptomics profiling

To further characterize inter-patient heterogeneity, we applied an individual-level analysis pipeline to compare the transcriptomic profile of each patient against the control samples (see Methods).

The number of perturbed genes, as predicted by PenDA, varied markedly across patients since the number of upregulated and downregulated genes ranged from 553 to 1780, and from 332 to 1768, respectively (Fig. 5A). Over-representation analysis (ORA) was performed separately on these unranked gene lists to identify perturbed biological pathways. Pathways were mostly upregulated and inter-patient variability was also observed with numbers of upregulated and downregulated pathways ranging from 0 to 68, and from 0 to 8 across patients, respectively (Fig. 5B).

**Figure 5:**
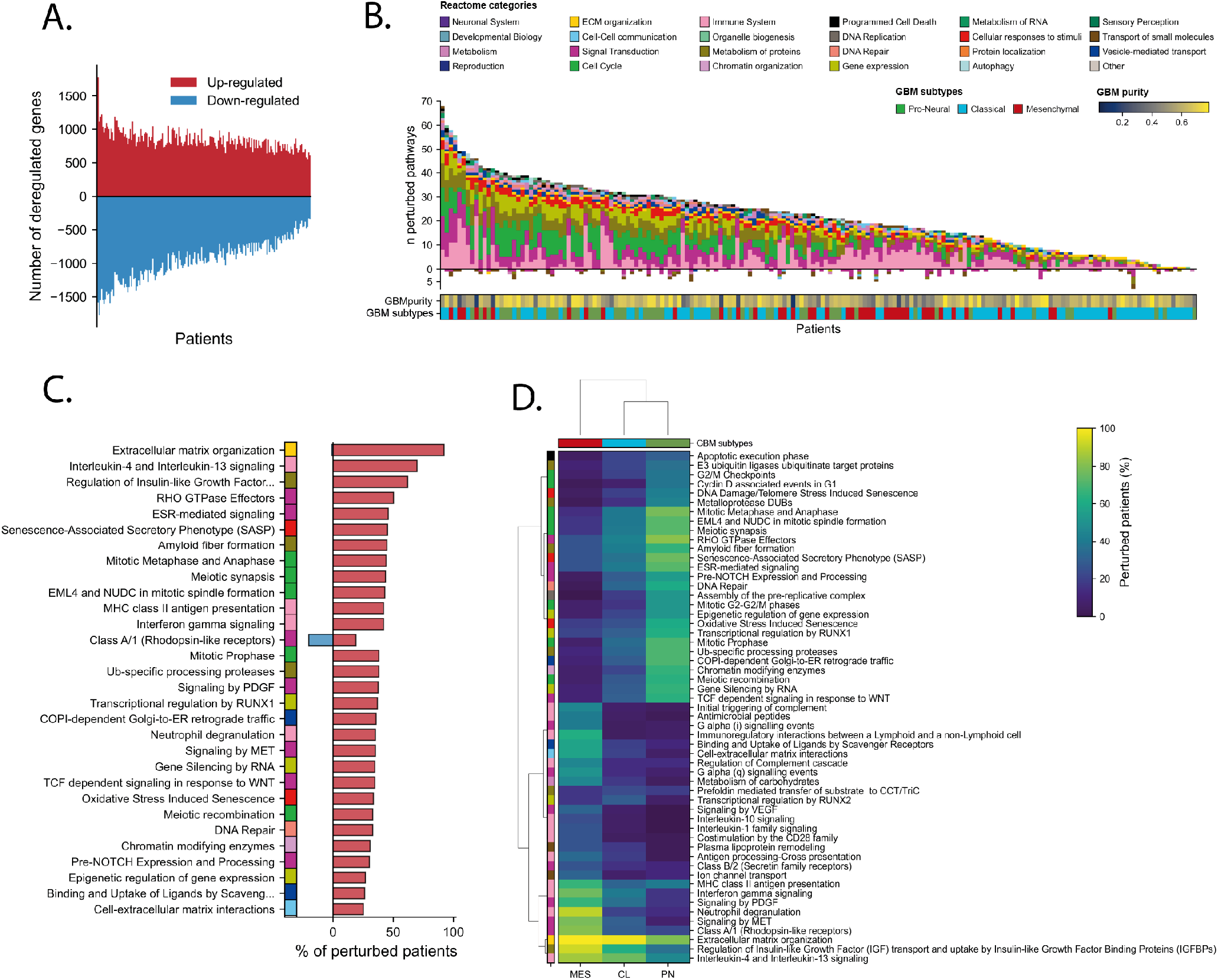
Individual-level analysis. (A) Number of up- and downregulated genes identified by PenDA in each patient. (B) Number of perturbed pathways identified by over-representation analysis (ORA) in each patient, stratified by Reactome pathway category. Enrichment analyses were performed separately on up- and downregulated gene lists, corresponding to the upper and lower parts of the plot, respectively. (C) Bar plot showing the 30 most frequently perturbed pathways across the cohort, expressed as the percentage of patients in which each pathway was perturbed. Red bars indicate upregulated pathways, whereas blue bars indicate downregulated pathways. See (B) for the legend of the categories of the pathways. (D) Heatmap showing the most frequently perturbed pathways across GBM molecular subtypes. Hierarchical clustering was performed on both rows and columns. See (B) for the legend of the categories of the pathways.

The top enriched pathways across the cohort belonged to various Reactome categories (Fig. 5C). *Extracellular matrix organization* was the most recurrently affected pathway, and perturbed in 93.3% of patients. It was followed by *Interleukin-4 and Interleukin-13 signaling* and *Regulation of Insulin-like Growth Factor (IGF) transport and uptake by Insulin-like Growth Factor Binding Proteins (IGFBPs)*, perturbed in 69.8% and 62% of patients, respectively. Overall, 232 unique pathways were identified as perturbed across the cohort, out of the 417 tested pathways. However, only 9.05% of these pathways were perturbed in more than 30% of patients, while 73.7% were perturbed in fewer than 10% of patients. This indicated a substantial inter-patient heterogeneity in perturbed pathways despite the recurrence of broader functional themes.

We further investigated gene and pathway perturbations across GBM molecular subtypes. Neither the number of perturbed genes nor that of dysregulated pathways was significantly associated with GBM subtypes (ANOVA). In addition, no pathway was consistently perturbed across all patients within any given subtype, with the notable exception of the top-ranked *Extracellular matrix organization* pathway, which was perturbed in 100% of MES patients and 97.7% of CL patients (Fig. 5D). Thus, pathway-level perturbations remained highly heterogeneous even among patients sharing the same molecular subtype. MES patients showed pronounced perturbations associated with the immune system and signal transduction categories. PN patients displayed a set of frequently perturbed pathways belonging to various categories that were largely unaffected in the other molecular subtypes.

Overall, these results highlighted the substantial inter-patient heterogeneity of pathway deregulation in GBM. Only a limited number of pathways were consistently perturbed across patients, even among those of similar molecular subtypes. This suggested that the current GBM subtype classification could encompass substantial inter-patient heterogeneity in the specific molecular pathways affected.

### Concordance between methods

To assess the agreement between the population-level and individual-level approaches, we compared pathway rankings based on adjusted p-values at both the cohort (Fig. 6A) and GBM subtype levels (Supplementary Fig. 3) using Spearman correlation. For the individual-level approach, cohort- and subtype-level rankings were obtained by calculating the arithmetic mean of pathway ranks across all patients or across patients within each subtype, respectively. Although the individual-level approach was not designed to establish a population-wide ranking of pathway perturbations, comparing its aggregated rankings with those obtained from the population-level approach provided an opportunity to assess their overall consistency. At the cohort level, population and individual rankings showed a significant but moderate positive correlation (Spearman’s *ρ* = 0.51, p < 0.0001; Fig. 6A). Similar correlation strengths were observed across all GBM subtypes (Supplementary Fig. 3), highlighting a moderate agreement between both approaches, irrespective of tumor subtype.

**Figure 6:**
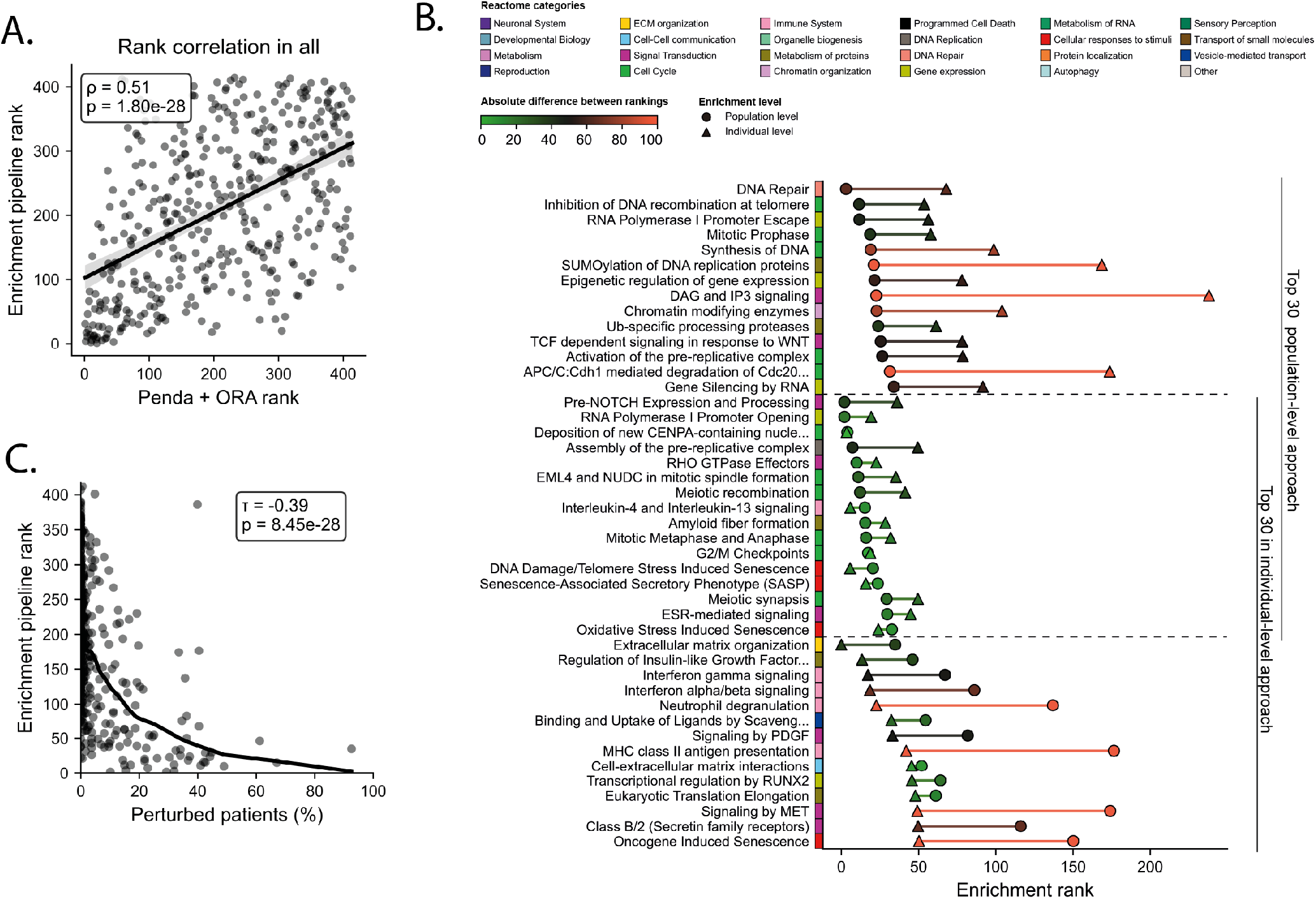
Concordance between methods. (A) Scatter plot with regression line showing the correlation between pathway rankings obtained from individual-level and population-level analyses considering the global dataset. (B) Comparison of the top 30 pathways identified by the population-level and individual-level approaches. Pathways are grouped into three categories according to their presence in the two rankings: population-level-specific pathways (N = 14, top), shared pathways (N = 16, middle), and individual-level-specific pathways (N = 14, bottom). Circles represent population-level rankings, while triangles represent individual-level rankings. Connecting lines highlight differences in pathway rankings between the two approaches. Circles, triangles and line colours indicate the absolute difference in ranking. Reactome pathway categories are colour-coded along the y-axis. (C) Scatter plot illustrating the relationship between pathway rankings from the population-level analysis and the percentage of patients exhibiting pathway perturbation in the individual-level analysis. The black curve represents a locally weighted scatterplot smoothing (LOWESS) fit, capturing the underlying non-linear monotonic trend.

To further assess the agreement between the population-level and individual-level approaches, we compared their respective top 30 pathways (Fig. 6B). Sixteen pathways were shared between both enrichment strategies and achieved consistent ranking across analysis. These pathways were notably associated with cell cycle, senescence, RHO GTPase signaling, and interleukin-4 and interleukin-13 signaling. Differences in ranking were more pronounced among pathways identified by only one of both approaches. Pathways uniquely ranked among the top 30 by the population-level approach were predominantly associated with cell cycle, gene expression, protein metabolism, and DNA repair. In contrast, pathways uniquely identified in the top 30 of the individual-level approach covered a broader range of biological processes, including immune-related pathways, extracellular matrix organization, senescence, and signaling.

Finally, we examined the relationship between the ranking of a pathway in the population-level approach and the proportion of patients exhibiting perturbation of the same pathway in the individual-level analysis (Fig. 6C). A significant but moderate negative monotonic association was observed between both quantities (Kendall’s *τ* = -0.39, p < 0.0001), suggesting that pathways ranked more highly by the population-level approach tended to be perturbed in a larger proportion of patients.

Overall, despite their different analytical principles and objectives, the population-level and individual-level approaches showed a moderate but significant agreement. Notably, pathways identified as strongly dysregulated at the population level also tended to exhibit perturbations across a larger proportion of individual tumors. However, this proportion remained relatively limited, highlighting the substantial inter-patient heterogeneity characteristic of GBM. These findings support the complementary use of both approaches to capture recurrent pathway alterations at the cohort level while preserving patient-specific patterns of molecular perturbation.

## DISCUSSION

As cancer is a network disease ^51^, understanding its molecular basis requires moving beyond individual differentially expressed genes or proteins to examine coordinated changes in cellular functions. Pathway enrichment analysis support this shift by mapping molecular alterations to biological pathways ^7^.

First, the reliability and interpretability of pathway enrichment analyses may depend on the size and redundancy of the database selected to define pathways ^16^. To address this issue, we used Reactome, a comprehensive and actively maintained database, and developed a pruning algorithm that exploits its hierarchical structure to reduce the number of pathways and their overlap. This strategy reduced the number of pathways by 84.14% while retaining 97% of the genes in the original database. We then benchmarked this reduced database against the full database using semi-synthetic datasets. Across perturbation scenarios, the pruned database yielded higher recall@k but lower precision@k for k values from 1 to 100, while AUPR@k remained comparable. However, when the analysis was restricted to k values from 1 to 30, the pruned database increased recall@k without compromising precision@k, and showed an improved AUPR@k. These findings, together with improved biological interpretability afforded by fewer pathways, supported the use of pruned Reactome for pathway enrichment analysis in this study. Nevertheless, reducing pathway number and redundancy comes at the cost of biological granularity, as specialized biological processes may be lost during pathway selection. Thus, no single pathway collection is likely to be optimal for every analytical purpose. We therefore suggest selecting the Reactome version according to the biological question and the level of pathway detail required. The pruned version may be particularly useful for obtaining a broad overview of perturbed biological processes, whereas the full or cropped versions (or subsets of them) may be more appropriate for investigating specific functional categories.

Next, based on previous studies showing that the combination of enrichment methods can improve performance ^14,15^, we evaluated the enrichment strategy consisting of the combination of GSEA and ROntoTools, using the same benchmark framework. Overall, combining GSEA and ROntoTools improved enrichment performance compared with either method alone, yielding higher reciprocal ranks, recall@k and AUPR@k while maintaining comparable precision@k, for k values from 1 to 100. Although GSEA is widely adopted by the research community, ROntoTools remains relatively underused ^9^. This may be partly explained by several limitations that hinder its use as a standalone method, including its inability to predict the direction of pathway perturbation and its reliance on pathway topology information, which is not available for all pathways. Our proposed pipeline addresses these limitations by leveraging the strengths of ROntoTools to improve GSEA performance.

Then, we applied this optimized enrichment strategy to transcriptomic data from the CPTAC–GBM cohort ^34^ to investigate pathway perturbations in GBM tumor cells and their microenvironment. This population-level assessment of pathway perturbations was performed for the whole cohort or for each of the three GBM molecular subtypes separately, and was complemented with an individual-level approach based on PenDA ^4^ and ORA, which enabled patient-specific enrichment analysis. Such a multi-scale strategy is particularly relevant for GBM that shows high inter-patient variability as the population-level analyses may mask patient-specific alterations.

The population-level optimized pipeline applied to GBM transcriptomics identified the upregulation of pathways involved in *cell cycle* and *DNA repair*, in line with well-established previous reports ^52,53^. Other identified perturbations were also consistent with established GBM-associated alterations, including those affecting transcriptional and epigenetic regulation ^54,55^, senescence ^56^, RHO GTPase signaling ^57,58^ and post-translational modifications ^59^. The GBM subtype-level analyzes confirmed distinct patterns, with stronger cell cycle enrichment in PN tumor samples, in agreement with previous findings ^60^. Immune-related signatures were enriched in MES tumors, consistent with the strong immune infiltration highlighted by the deconvolution, and documented in the literature ^35,61,62^.

Importantly, several of these findings are also supported by independent proteomic evidence. In their meta-analysis of GBM proteomic datasets, Tribe et al. ^63^, using Reactome and ORA, identified alterations involving transcriptional and epigenetic alteration, RNA metabolism, DNA repair, RHO GTPases regulation and senescence. The convergence between these proteomic findings and our transcriptomic results suggests that several GBM-associated biological alterations are consistently perturbed at both the transcript and protein levels, despite differences in the underlying datasets and analytical approaches. However, their relative prominence differed, with cell cycle-related processes being less prominent in their reported enrichment results.

Individual-level analysis of the same dataset using PenDA and ORA further highlighted the substantial heterogeneity of pathway perturbations across GBM patients. Although Extracellular matrix organization emerged as the most recurrently perturbed pathway, affecting over 90% of patients, most other pathways showed limited recurrence, with nearly 70% being perturbed in fewer than 10% of patients. This heterogeneity was also observed within molecular subtypes, for which no pathway was consistently perturbed across all patients, except for Extracellular matrix organization in MES and CL tumors. These findings suggest that molecular subtype classification alone does not fully capture the diversity of pathway-level alterations in GBM.

The comparison between population-level and individual-level enrichment analyses revealed a moderate but significant agreement, suggesting that both approaches capture overlapping aspects of GBM-associated pathway perturbation. Pathways strongly enriched at the population level were not necessarily perturbed across all patients, highlighting the extent of inter-patient heterogeneity and the limitations of extrapolating cohort-wide signals to individual tumors. These findings illustrate a trade-off between statistical robustness and patient-specific resolution, reflecting the different objectives and analytical strengths of population-level and individual-level approaches. The population-level approach provides a robust framework for identifying recurrent pathway alterations by combining DE analysis with complementary enrichment methods (GSEA and ROntoTools). In contrast, the individual-level approach offers a more personalized characterization of tumor-associated perturbations, revealing molecular alterations that may be overlooked when analyzing the cohort collectively. However, this patient-specific resolution comes at the cost of potentially decreased precision as demonstrated by Nguyen et al. ^12^ due to the reliance on ORA, which operates on discrete gene lists and does not account for the magnitude of expression changes. Extending PenDA beyond its current binary output to provide continuous gene-level perturbation scores could enable more informative downstream analyses, including rank-based enrichment methods such as GSEA and ROntoTools. Together, these findings support a multi-scale enrichment strategy in which population-level analyses provide statistical robustness for identifying recurrent alterations, while individual-level analyses complement these findings by capturing inter-patient heterogeneity.

Overall, this work introduces an optimized framework for pathway enrichment analysis that integrates pathway redundancy reduction, complementary enrichment methods, and population- and individual-level analyses. Its application to GBM highlights the importance of integrating population-level and individual-level analyses to capture both recurrent biological alterations and patient-specific heterogeneity. Beyond GBM, this framework could be extended to other biological contexts, providing a flexible approach to investigate disease-associated molecular perturbations at different biological scales.

## ACKNOWLEDGMENTS

We thank Prof. Angélique Stéphanou (Université Grenoble-Alpes, France) and Prof. Gibin Powathil (Swansea University, UK) for fruitful discussions.

This work was supported by program grants awarded to SPV from : Fondation ARC (PGA1–RF20190208576), European Research Council (ERC TargetSWitch 101077864), INSERM ATIP-Avenir / La Ligue Contre le Cancer (2018), Agence Nationale pour la Recherche (ANR tremplin-ERC(9)2020), Gustave Roussy Foundation for the Programme Emergent Epigénétique and program grants to Gustave Roussy: INCa-DGOS-Inserm_12551 SIRIC2, INCa-DGOS-Inserm-ITMO Cancer_18002 SIRIC EpiCURE.

This work was also supported by program grants awarded to AB from the INSERM ATIP-Avenir / Plan Cancer programme (20182023), the Institut Curie Foundation, the INSERM ITMO Cancer through two "Mathématiques & Informatique contre le cancer" grants (20222025 and 2026-2030), and INSERM FC3R (20242025).

Jorge Bretones Santamarina was supported by a PhD scholarship from MESRI through Université Paris-Saclay (France), the Institut Gustave Roussy Foundation, and the Institut Curie Foundation.

Thibault Delobel was supported by a PhD scholarship from MESRI through PSL University and Institut Curie (20232026), the Fondation ARC pour la recherche sur le cancer (20262027), the 2026 innovation grant from the Rotary Club Saint-Cloud, and the Institut Curie Foundation.

## AUTHOR CONTRIBUTIONS

Conceptualization: TD, JBS, KS, MR, AB Methodology: TD, JBS, KS, CD, MR, AB Investigation: TD, JBS, KS, CD, SPV, MV, AI, MR, AB Visualization: TD, JBS Writing: TD, JBS, KS, MR, AB Editing: TD, JBS, KS, MV, AI, MR, AB Funding Acquisition: TD, SPV, AB Supervision: MR, AB.

