## Supplementary figures for "Optimized population-level pathway enrichment framework and comparison with patient-level approaches: application to glioblastoma"

[1] Institut Curie, Inserm U1331, Cancer Systems Pharmacology team, MINES ParisTech, CBIO, PSL Research University, Saint-Cloud, France
[2] AstraZeneca, AI for Science Innovation (AISI), Enterprise AI (EAI)
[3] Department of Mathematics, Swansea University, Swansea, SA1 8EN, United Kingdom
[4] Univ. Grenoble Alpes, CNRS, UMR 5525, VetAgro Sup, Grenoble INP, TIMC, 38000 Grenoble, France
[5] Institute for Advanced Biosciences - IAB, Université Grenoble-Alpes, INSERM U1209, CNRS UMR 5309, Grenoble, France
[6] Inserm, Sorbonne Universite, Universite Paris Cité, Centre de Recherche des Cordeliers, F-75006, Paris, France.
[7] Team "Oncogenic functions of beta-catenin signaling in the liver", Équipe labellisée par la Ligue Nationale contre le Cancer.
[8] Inserm U981, ATIP-Avenir, ERC StG, Equipe labellisée ARC Recherche Fondamentale, Institut Gustave Roussy, Villejuif, France
[9] Drug Development Department (DITEP), Institut Gustave Roussy, Villejuif, France
[10] University College London, Cancer Institute, London, United Kingdom
[11] Paris Brain Institute/UMR 7225/INSERM U 1127/Sorbonne Université, Paris, France
[12] Neuro-oncology Service, Neurology Institute, AP-HP, Pitié-Salpêtrière Hospital, Paris, France
[*] Corresponding author (annabelle.ballesta@curie.fr)



*Last compiled on: November 25, 2026*


### SUPPLEMENTATY

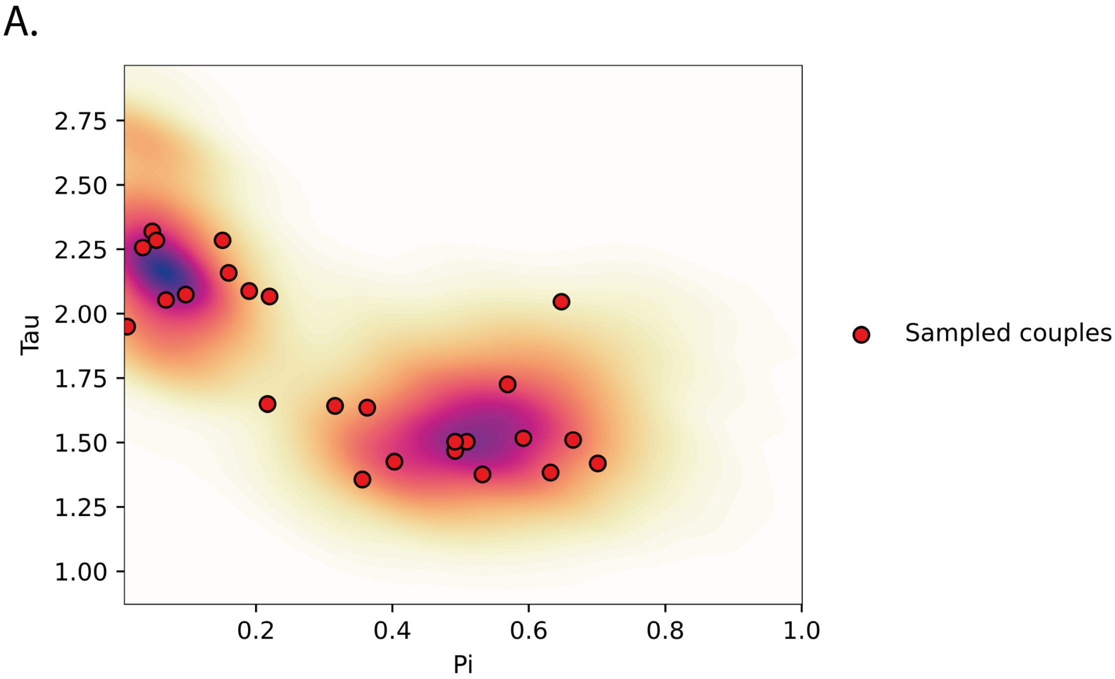


**Supplementary figure 1. Benchmark parameter sampling.**
(A) Heatmap showing the bivariate Gaussian kernel density estimate (KDE) fitted to the joint distribution of $\tau$ and $\pi$ derived from the data. Red circles indicate the sampled couples ($\tau$, $\pi$), with sampling probabilities proportional to the estimated local density.

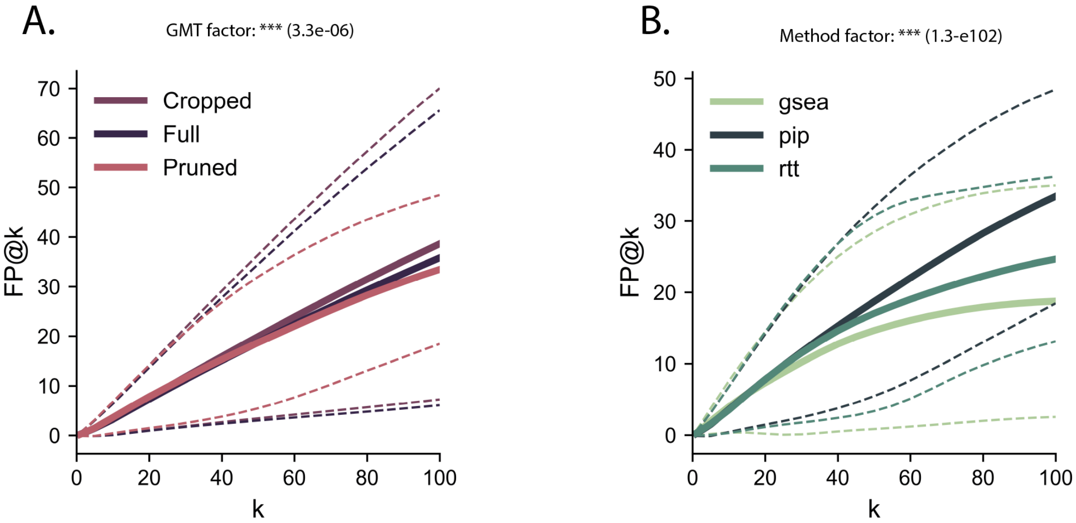


**Supplementary figure 2. Benchmark of Reactome pruning and optimized enrichment pipeline**
(A–B) FP@k computed for each k value, ranging from 1 to 100. Solid and dashed lines indicate the average and standard deviation across benchmark scenarios, respectively. (A) Performance of the combined enrichment pipeline using the pruned, cropped or full Reactome versions. (B) Performance of GSEA, RonToTools and the combined GSEA–ROntoTools pipeline.

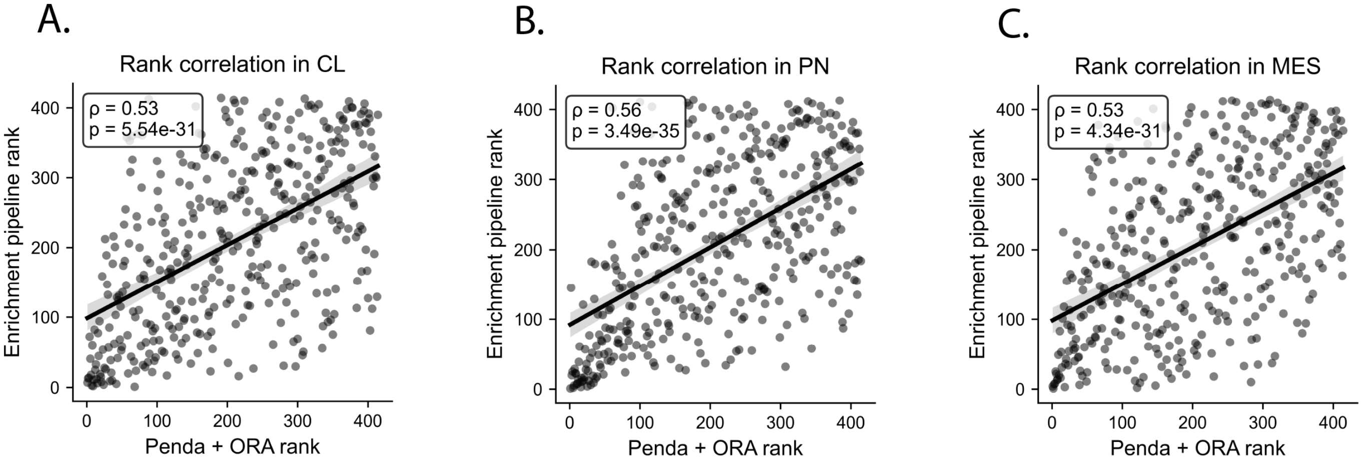


**Supplementary figure 3. Concordance between methods at the GBM subtype level.**
(AC) Scatter plots with regression lines showing the correlation between pathway rankings obtained from individual-level and population-level analyses within the Classical (A), proneural (B), and mesenchymal (C) GBM subtypes.
